# Computational Screening of Peruvian Natural Products Targeting Sterol 14-alpha-Demethylase in *Aspergillus fumigatus*: Identification of Potential Antifungal Lead Compounds

**DOI:** 10.64898/2026.12.07.771942

**Authors:** Víctor E Villarreal-La Torre, Leslie Pamela Larico-Ramirez, Rocío Espinoza Chavez, Miguel Angel Chávez-Fumagalli

**Author notes:** Corresponding author: Miguel A. Chávez-Fumagalli.

## Abstract

Fungal infections represent an increasingly significant cause of respiratory morbidity worldwide. *Aspergillus fumigatus* is the primary etiological agent of allergic bronchopulmonary aspergillosis, a condition associated with substantial mortality. Managing this disease remains challenging because of limitations in currently available antifungal therapies, particularly the emergence of antifungal resistance and the limited chemical diversity of existing agents. This study aimed to identify natural product-derived compounds with potential antifungal activity against *A. fumigatus* through an integrated computational approach. We used protein–protein and protein–compound interaction networks, physicochemical characterization, and druggable binding pocket predictions to identify and prioritize two targets in the ergosterol biosynthetic pathway: sterol 14-alpha demethylase CYP51B (E9QY26) and sterol 24-C-methyltransferase Erg6 (Q4W9V1). A chemical library comprising 449 natural products obtained from PeruNPDB, LaNAPDB, and NuBBEDB was assembled for virtual screening. Blind molecular docking using AutoDock Vina identified two candidate compounds targeting E9QY26 and four targeting Q4W9V1. The selected protein–ligand complexes were subsequently investigated through molecular dynamics simulations, using posaconazole and terbinafine as reference compounds for CYP51B and Erg6, respectively. Binding free energies were further estimated using the molecular mechanics/generalized Born surface area (MM-GBSA) approach. Among the evaluated compounds, pelargonidin-3-caffeoylrutinoside-5-glucoside (PeruNPDB_82) and D5-avenasterol (PeruNPDB_102) exhibited the most favorable predicted binding free energies against CYP51B and Erg6, respectively. Overall, these computational findings provide a rationale for considering these natural products as promising starting points for antifungal drug discovery. Their molecular scaffolds may serve as valuable templates for the rational design and optimization of novel analogues, warranting further investigation through experimental validation, particularly *in vitro* enzymatic assays.

## Introduction

Fungal infections constitute an increasingly significant threat to global public health, affecting patients with underlying diseases, immunosuppression, or pre-existing pulmonary damage. It is estimated that approximately 6.5 million invasive fungal infections occur each year, resulting in more than 3.8 million deaths (Hoenigl et al., 2024). Among these, invasive aspergillosis represents one of the leading causes of mortality in immunocompromised patients, particularly those with hematologic malignancies, solid organ transplantation, or intensive immunosuppressive therapy (Bongomin et al., 2017; Denning, 2024).

Allergic bronchopulmonary aspergillosis (ABPA), predominantly caused by *Aspergillus fumigatus*, constitutes another relevant clinical concern, with higher prevalence in Europe and Central and South America (Ajayababu et al., 2026; Greenberger, 2002). This condition primarily affects patients with asthma and cystic fibrosis, although it has also been documented in individuals with sequelae of tuberculosis, chronic obstructive pulmonary disease (COPD), and other chronic respiratory disorders (Ajayababu et al., 2025, 2026; Greenberger, 2002). The clinical complexity of ABPA and other forms of aspergillosis is further exacerbated by the growing burden of antifungal resistance, a phenomenon that continues to expand globally.

Currently, only five major classes of antifungal agents are available, and their efficacy is limited by toxicity, poor tissue penetration, drug–drug interactions, and the emergence of acquired or intrinsic resistance across multiple fungal species. The limited chemical diversity of current antifungals complicates the treatment of filamentous fungal infections, especially those caused by *A. fumigatus*, which has evolved complex resistance mechanisms such as Sterol 14-alpha demethylase (*CYP51A)* mutations (“Antimicrobial Resistance: A Silent Pandemic,” 2024).

Climate change has emerged as a key driver of the geographic expansion and thermal adaptation of fungal pathogens. Rising temperatures, wildfires, and flooding events have favored the selection of more thermotolerant and resistant strains, enabling fungal infections to appear in regions previously considered non-endemic (Nnadi & Carter, 2021; Seidel et al., 2024). This phenomenon not only increases human exposure but also promotes resistance in *A. fumigatus* due to the intensive use of azoles in agriculture, leading to pan-azole cross-resistance in environmental pathogens (Berger et al., 2017).

In response to this crisis, the World Health Organization (WHO) published the first fungal priority pathogen list in 2022, classifying species into critical, high, and medium priority categories based on their public health impact and research urgency. Azole-resistant *A. fumigatus* was included in the critical priority group, alongside *Candida auris* and *Cryptococcus neoformans*, due to its high morbidity, mortality, and antifungal resistance (Casalini et al., 2024). This classification underscores the need to strengthen epidemiological surveillance, improve early diagnosis, and optimize clinical management, particularly in low- and middle-income countries where the burden of aspergillosis continues to rise (Rafique et al., 2026).

Against these conditions, the search for new antifungal candidates has become a global priority. Natural products have proven to be a prolific source of bioactive scaffolds, providing structural diversity and novel mechanisms of action (Heard et al., 2021). Recent studies have identified natural metabolites with antifungal potential (Villarreal-La Torre et al., 2026), and the rational modification of natural compounds has enabled the development of innovative molecules with antifungal activity (Khwaza & Aderibigbe, 2023). A paradigmatic example is ibrexafungerp, the first orally administered triterpenoid antifungal that inhibits glucan synthase, derived from the natural product enfumafungin, and considered a significant advance in diversifying the antifungal arsenal (Jallow & Govender, 2021). This evidence confirms that natural products remain an underexplored source of antifungal agents, including metabolites from lichens, plants, and microorganisms that exhibit activity against biofilms, essential metabolic pathways, and virulence factors (Li et al., 2025).

The increasing global burden of *A. fumigatus* infections, the expansion of antifungal resistance, and the limited chemical diversity of available drugs highlight the urgent need to identify new candidates derived from natural products. This approach not only enables the exploration of unprecedented chemical structures but also opens opportunities to develop more effective, safer, and accessible therapies for the treatment of aspergillosis and other invasive mycoses.

## Methods

### Protein-Protein and Protein-Chemical Interaction Networks of Sterol 14-alpha Demethylase CYP51B

Information on the Sterol 14-alpha demethylase CYP51B from *Aspergillus fumigatus* (strain ATCC MYA-4609 / CBS 101355 / FGSC A1100 / Af293) (ID: E9QY26) was retrieved from the UniProt database (http://www.uniprot.org/) (Bateman et al., 2025), accessed in December 2024. First, to evaluate the functional relationships of E9QY26 protein–protein interactions (PPI), networks were constructed using the Search Tool for the Retrieval of Interacting Genes/Proteins (STRING) database (v12.0) (https://string-db.org, accessed in December 2024) (Szklarczyk et al., 2015). The resulting interaction networks were imported into the Cytoscape platform (v3.9.1) (Shannon et al., 2003) for visualization and topological analysis. Network centrality measures were computed using the CytoHubba plugin (Chin et al., 2014) with node ranking based on the Maximal Clique Centrality (MCC) algorithm to identify key hub proteins. Functional enrichment of the network nodes was performed using the StringApp plugin (Doncheva et al., 2019). Gene Ontology (GO) terms, including Biological Process (BP), Molecular Function (MF), and Cellular Component (CC), were retrieved, along with associated pathways. Secondly, the interaction network between the commercially available antifungal drugs, namely Miconazole (PubChemCID: 4189), Voriconazole (PubChemCID: 71616), Posaconazole (PubChemCID: 468595), Itraconazole (PubChemCID: 55283), Fluconazole (PubChemCID: 3365), and Ketoconazole (PubChemCID: 456201), and the E9QY26-PPI-network was created using STITCH (Kuhn et al., 2007). Network visualization settings followed Cytoscape defaults, while node colors and shapes were manually adjusted to reflect MCC-derived centrality scores and biological relevance.

### Analysis of physicochemical properties

Additionally, the physicochemical properties of the E9QY26-PPI-network components were analyzed using the ProtParam tool on the ExPASy server (https://web.expasy.org/protparam/, accessed in March 2025) (Gasteiger et al., 2005) to assess the following parameters: (1) molecular weight; (2) theoretical isoelectric point (pI) calculated using the Bjellqvist method; (3) stability predictors, including the instability index (values >40 indicating instability) and aliphatic index (thermostability proxy); and (4) hydrophobicity via the grand average of hydropathicity (GRAVY; positive values denote hydrophobic character).

### Druggable Pocket Identification

The 3D models of the E9QY26-PPI-network — namely Squalene epoxidase erg1 (ID: E9R5G2), Sterol 24-C-methyltransferase erg6 (ID: Q4W9V1), Squalene synthase erg9 (ID: Q4WAG4), Delta(14)-sterol reductase erg24B (ID: Q4WJJ9), Delta(14)-sterol reductase erg24A (ID: Q4WKA5), Sterol 14-alpha demethylase cyp51A (ID: Q4WNT5), 3-keto-steroid reductase erg27 (ID: Q4WQ42), and Ergosterol biosynthesis protein Erg28, putative (ID: Q4X116)—were retrieved from AlphaFold’s (David et al., 2022) through the UniProt database (http://www.uniprot.org/, accessed in June 2025), while for E9QY26 the 3D model was retrieved from the Protein Data Bank (PDB ID: 6CR2).

The druggability for each model was assessed with the PASSer server (https://passer.smu.edu/, accessed in September 2025) (Tian et al., 2021), which locates potential binding pockets within a protein’s structure based on their size, shape, and chemical properties and analyzes these pockets for “druggability,” comparing them to known drug-binding sites for similarity and ranking the pockets, up to 100%, based on their overall potential, and with the DoGSiteScorer server (https://proteins.plus/help/dogsite, accessed in September 2025) (Volkamer et al., 2012), in which the druggability of a pocket can be automatically predicted through the analyses of its size, shape, and chemical features. Considering all descriptors, the DoGSiteScorer server provides a drug score value (0-1) for a selected pocket. Subsequently, the 3D models were uploaded into UCSF ChimeraX (Pettersen et al., 2020), where visualization and structural analysis were performed

### Data Collection, Molecular Properties Calculation, and Analysis

The data collection and analysis were adapted from (Barazorda-Ccahuana et al., 2024). In this way, the simplified molecular-input line-entry system (SMILES) of NPs previously described were retrieved from the Peruvian Natural Products Database (PeruNPDB) online web server (https://perunpdb.com.pe/, accessed in December 2025), which contains the information on 280 NPs from Peruvian biodiversity (Barazorda-Ccahuana et al., 2023); from the “antifungal” active subset of the Latin American Natural Product Database (LANaPDB), which contains the information on 34 NPs from Latin American biodiversity (Gómez-García et al., 2024), and from NuBBE_DB_ which includes the information on 129 NPs from Brazilian biodiversity (Pilon et al., 2017), both accessed in December 2025 and downloaded from the COlleCtion of Open Natural prodUcTs (COCONUT) online web server (https://coconut.naturalproducts.net/) (Sorokina et al., 2021). Correspondingly, the SMILEs from the commercially available antifungal drugs aforementioned were obtained from the PubChem database (https://pubchem.ncbi.nlm.nih.gov/, accessed in December 2025) (Kim et al., 2025). To cross-reference datasets, the InChIKey strings for each molecule were calculated in Python using the RDKit package (*RDKit*, n.d.), loaded into R 4.1.0, and processed with the package ‘nVennR’ version 0.2.3 (Pérez-Silva et al., 2018) to identify duplicate entries.

DataWarrior was employed to generate the dataset’s structure data files (SDFs). We then uploaded the data to the Konstanz Information Miner (KNIME) Analytics Platform (Berthold et al., 2008), where we used the “Molecular Type Cast” and “RDKit Structure Normalizer” nodes to curate the dataset’s chemical structures. We also used the “RDKit Optimize Geometry” node to calculate the molecule’s energy in kcal/mol using the MMFF94 force field over 10000 iterations. The “Lipinski’s Rule-of-Five” node was employed to calculate physicochemical properties of therapeutic interest—namely, molecular weight (MW), octanol/water partition coefficient (clogP), number of H-bond donor atoms (HBD), and number of H-bond acceptor atoms (HBA)—of the dataset. To generate a visual representation of the chemical space of the dataset for the auto-scaled properties of pharmaceutical interest, principal component analysis (PCA), which reduces data dimensions by geometrically projecting them onto lower dimensions called principal components (PCs), was calculated by the “PCA” KNIME node. Three-dimensional scatterplot representations were generated using the Plotly KNIME node for PCA. To examine the structural nature and similarity of the compounds that make up the dataset, a chemical diversity plot based on a substructure fragment dictionary-based binary fingerprint (FragFp) was also created using DataWarrior.

### Structure-based virtual screening

The NP datasets were imported into OpenBabel using the Python Prescription Virtual Screening Tool (PyRx) (Dallakyan & Olson, 2015) and were subjected to energy minimization. PyRx performs structure-based virtual screening by applying docking simulations using the AutoDock Vina tool (Trott & Olson, 2010). The 3D models were uploaded as macromolecules, and a thorough search was carried out by enabling the “Run AutoGrid” option, which creates configuration files for the grid parameters and the lowest-energy pose, and then the “Run AutoDock” option, which uses the Lamarckian GA docking algorithm. To ensure a comprehensive exploration of potential binding sites, blind docking was employed. The entire set of modeled 3D models was used as the search space for the study with this approach. Binding affinity results were standardized via Z-score normalization across the ligand dataset. A statistical cutoff of ±1.96, corresponding to a significance level of 0.05, was used to define ligands with favorable binding interactions. The results were visualized in GraphPad Prism (v10.0.2; GraphPad Software, San Diego, CA, USA; http://www.graphpad.com) as violin plots, allowing comparative interpretation of binding energy distributions.

For the selected compounds, the Tanimoto similarity score was calculated for clustering. The atom-pair-based fingerprints of the compounds were obtained using the “ChemmineR” package (Cao et al., 2008) in the R programming environment (version 4.0.3), and heatmaps were generated for visualization. Also, to examine the structural nature and similarity of the compounds that make up the dataset, a chemical diversity plot based on a substructure fragment dictionary-based binary fingerprint (FragFp) was created using DataWarrior (Čmelo et al., 2021).

### System Preparation and Molecular Dynamics Simulation

For E9QY26, the molecular systems were constructed with the heme cofactor retained, and ligands were placed exclusively in the active site of chain B, in accordance with the docking results. Posaconazole was included as a positive control. For Q4W9V1, terbinafine (PubChemCID: 5282481) was analyzed as a positive control. In both cases, simulations of the ligand-free protein (apo form) were performed as reference systems.

Molecular dynamics (MD) simulations were conducted using GROMACS 2026.2 for 500 ns at 309.65 K, following a standard protocol for protein–ligand complexes (*Protein-Ligand Complex*, n.d.). The CHARMM36 force field (February 2026 release) was used to parameterize the proteins, while ligand parameters were generated using CGenFF. The heme cofactor was described using the topologies available in CHARMM36. Each system was solvated in a cubic box containing TIP3P water molecules, and Na⁺ and Cl⁻ ions were added as required to neutralize the net charge. Subsequently, the systems underwent energy minimization and equilibration before the production phase. Trajectory coordinates were recorded at 50-ps intervals for subsequent analysis.

Structural stability was evaluated by calculating the root-mean-square deviation (RMSD), root-mean-square fluctuation (RMSF), radius of gyration (Rg), and solvent-accessible surface area (SASA). Protein–ligand interactions were examined using Maestro’s (Schrödinger) 2D ligand interaction diagram module, analyzing the final frame of each 500-ns simulation with a distance cutoff of 4.0 Å. Binding free energies were estimated using the MM-GBSA approach implemented in gmx_MMPBSA v1.6.4, considering the final 200 ns of each trajectory (300–500 ns). A total of 401 frames were analyzed per system, corresponding to frames 6000–10000 sampled at 10-frame intervals. For CYP51 systems, the receptor comprised chain B and its associated cofactor, whereas the entire protein was considered the receptor for ERG6. The 300– 500 ns interval was selected because RMSD profiles indicated that most complexes had reached a relatively stable conformational state by 300 ns.

## Results

### Computational Analysis of the Sterol 14-alpha demethylase cyp51B’s protein-protein interaction network

Advances in network biology have demonstrated the limitations of targeting individual proteins to treat complex diseases, highlighting the importance of understanding how proteins influence the function of intricate regulatory networks (Schrattenholz & Soskic, 2008); whereas E9QY26 interacts with 10 proteins, namely Lanosterol synthase erg7B (ID: Q4WQ95), Delta(14)-sterol reductase erg24B (ID: Q4WJJ9), Squalene epoxidase erg1 (ID: E9R5G2), Sterol 14-alpha demethylase cyp51A (ID: Q4WNT5), Ergosterol biosynthesis protein Erg28 (ID: Q4X116), 3-keto-steroid reductase erg27 (ID: Q4WQ42), Delta(14)-sterol reductase erg24A (ID: Q4WKA5), Sterol 24-C-methyltransferase erg6 (ID: Q4W9V1), Squalene synthase erg9 (ID: Q4WAG4), and Lanosterol synthase erg7A (ID: Q4WES9), showing equal centrality scores (Figure 1A). This organization suggests strong coordination among proteins involved in essential cellular processes and supports the concept of a conserved metabolic backbone. Within this framework, proteins associated with housekeeping functions rely on extensive, redundant interactions to maintain cellular homeostasis and ensure biological robustness.

**Figure 1.**
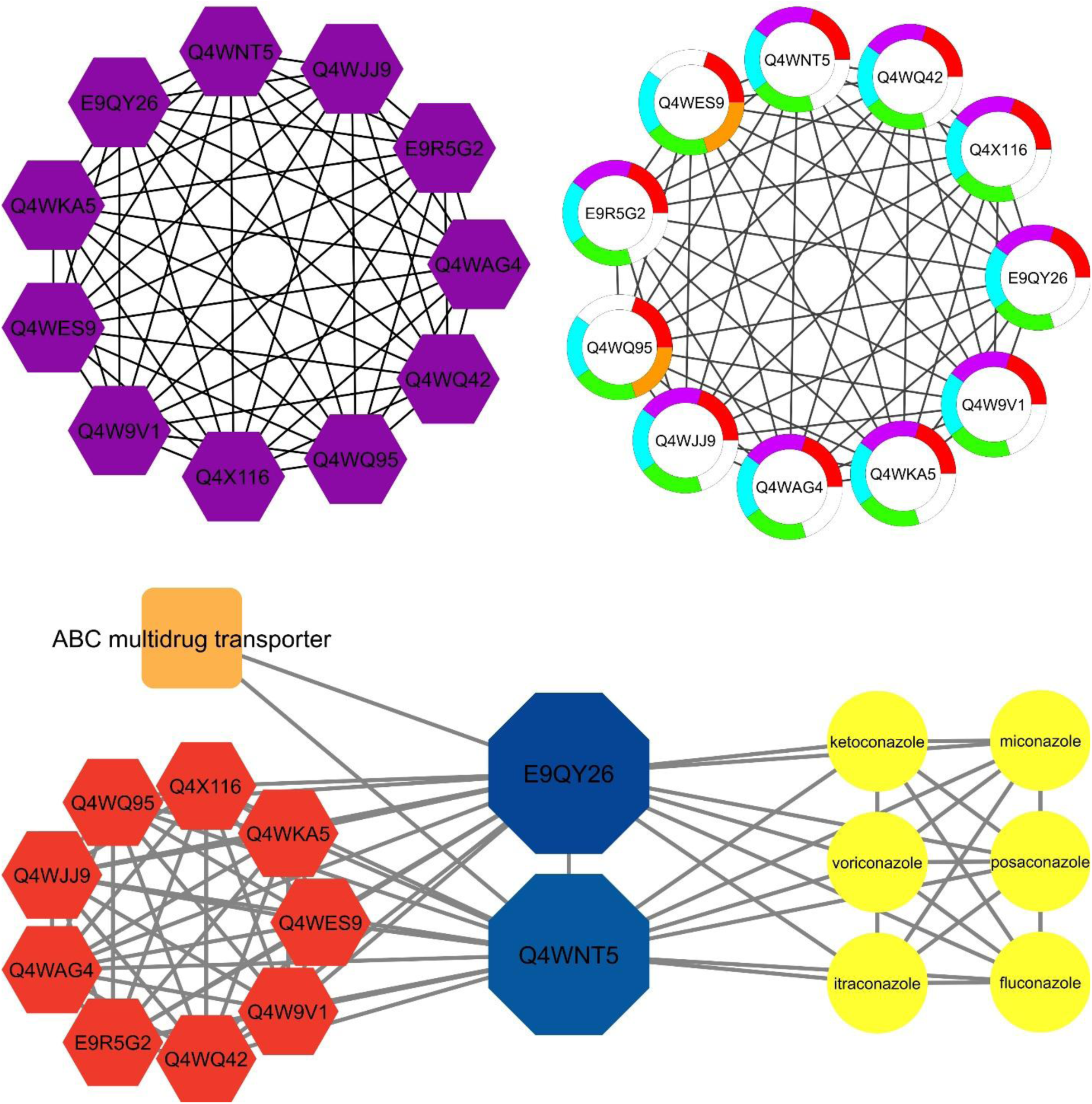
Protein-Protein and Protein-Chemical Interaction Networks Analysis. (A) Network diagram for CytoHubba ranking based on the Maximal Clique Centrality algorithm to identify key hub proteins; whereas Sterol 14-alpha demethylase CYP51B (ID: E9QY26), Squalene epoxidase erg1 (ID: E9R5G2), Sterol 24-C-methyltransferase erg6 (ID: Q4W9V1), Squalene synthase erg9 (ID: Q4WAG4), Delta(14)-sterol reductase erg24B (ID: Q4WJJ9), Delta(14)-sterol reductase erg24A (ID: Q4WKA5), Sterol 14-alpha demethylase cyp51A (ID: Q4WNT5), 3-keto-steroid reductase erg27 (ID: Q4WQ42), and Ergosterol biosynthesis protein Erg28, putative (ID: Q4X116). (B) The top 5 Gene Ontology (GO) biological processes that were functionally enriched in genes in the network were selected in order of highest strength with an FDR < 0.05, whereas the Steroid biosynthetic process (GO:0006694) is shown in red, the Ergosterol biosynthetic process (GO:0006696) is shown in purple, the Cellular lipid metabolic process (GO:0044255) is shown in cyan, the Cellular biosynthetic process (GO:0044249) is shown in green, and the Triterpenoid biosynthetic process (GO:0016104) is shown in orange. (C) Interaction diagram of the STITCH database between the E9QY26-PPI-network and commercially available azole antifungal drugs.

Figure 1B shows the biological process enrichment analysis, with the top 5 enriched Gene Ontology (GO) terms plotted. The Steroid biosynthetic process (GO:0006694), the Ergosterol biosynthetic process (GO:0006696), the Cellular lipid metabolic process (GO:0044255), and the Cellular biosynthetic process (GO:0044249) were associated with E9QY26 and with 9 other proteins in the network. In contrast, the Triterpenoid biosynthetic process (GO:0016104) was associated with Q4WQ95 and Q4WES9. The interacting compounds identified in the PPI network analysis are presented in Figure 1C. The commercially available azole antifungal drugs were found to interact with sterols E9QY26 and Q4WNT5. Additionally, the analysis identified the ABC multidrug transporter AtrF (ID: Q4WDD4), a pleiotropic efflux transporter belonging to the ATP-binding cassette (ABC) family. AtrF contributes to basal azole susceptibility and has been associated with azole resistance in *A. fumigatus* (Meneau et al., 2016).

### Data collection and target prioritization

SMILES representations of natural products (NPs) with previously reported antifungal activity were retrieved from LaNAPDB and NuBBEDB, yielding 34 and 129 compounds, respectively. Additionally, 280 SMILES-encoded natural products were obtained from the official PeruNPDB web server, while six commercially available azole antifungal drugs were retrieved from PubChem. After removing duplicate entries, a dataset comprising 449 unique molecules was obtained. Figure 2A provides a visual representation of the chemical space covered by this dataset. Principal component analysis (PCA) was employed to reduce the complexity of the chemical descriptors to three principal dimensions, facilitating the assessment of chemical diversity. The spatial distribution of the compounds provides insights into the structural diversity of the dataset: a broad dispersion indicates greater chemical diversity, whereas the clustering of compounds within restricted regions suggests shared chemical characteristics and potentially related biological activities. Furthermore, Figure 2B presents a similarity map highlighting clusters of structurally related compounds and illustrating the chemical diversity of the dataset. The color scale represents the degree of structural similarity to posaconazole, itraconazole, and ketoconazole. This structural diversity enhances the library’s potential for bioactivity screening and supports cheminformatics-driven drug discovery.

**Figure 2.**
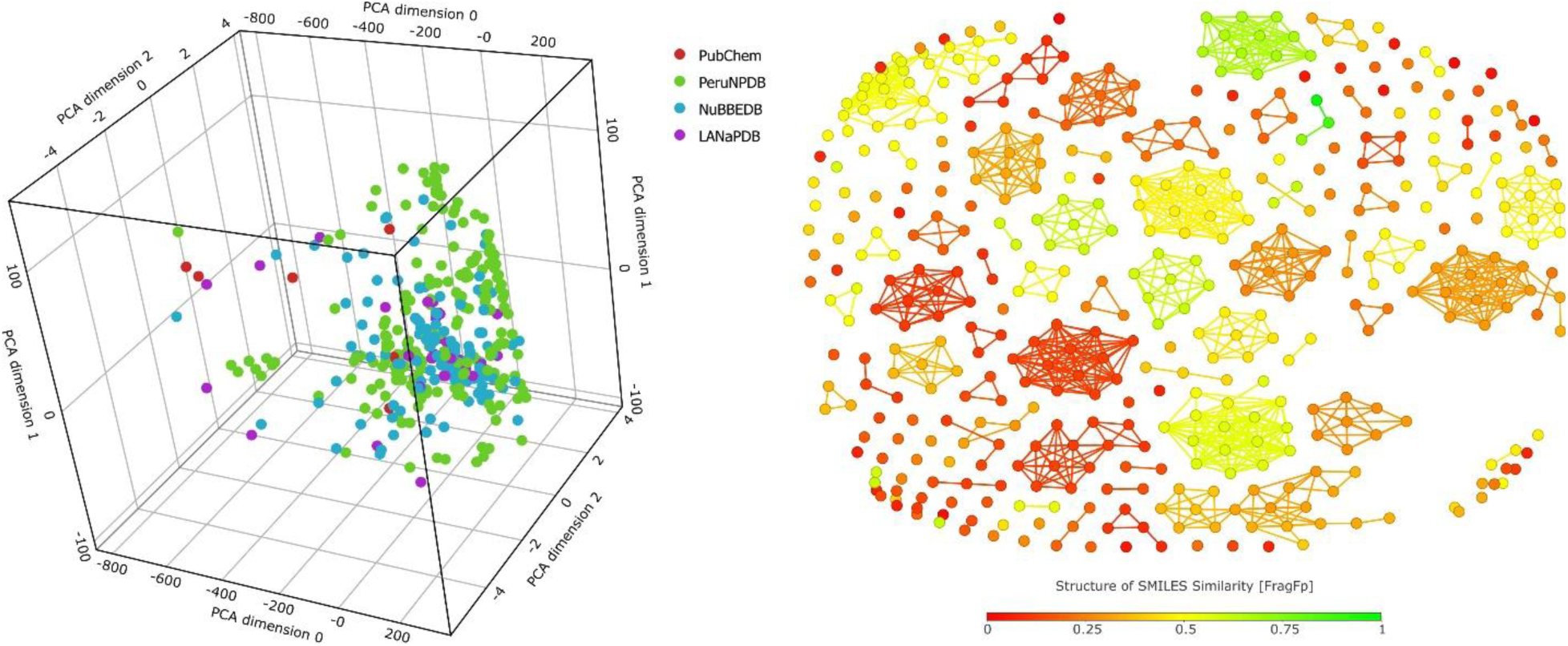
Molecular properties analysis. (A) The chemical space of the generated dataset is represented visually by 3D-PCA. (B) Structural similarity network (n = 449) generated using DataWarrior. Compounds are represented as nodes, while edges connect those with similar structures based on fragment-based fingerprints (FragFp). The color gradient, ranging from red to green, denotes an increase in structural similarity.

Physicochemical analysis highlighted notable variability among the 11 proteins constituting the PPI network (Table 1), with molecular weights spanning approximately 14–58 kDa. Most proteins exhibited basic to near-neutral theoretical isoelectric points (pI), whereas Q4W9V1, Q4WAG4, and Q4WQ42 displayed acidic characteristics, potentially reflecting differences in their molecular interaction profiles and subcellular localization. According to the instability index, the majority of proteins were predicted to be unstable, a property commonly associated with proteins involved in dynamic cellular regulation. In contrast, Q4W9V1 and Q4X116 were classified as stable, suggesting greater intrinsic structural stability and potentially prolonged intracellular persistence. Additionally, elevated aliphatic index values indicated moderate to high thermostability, while consistently negative grand average of hydropathicity (GRAVY) scores reflected a predominantly hydrophilic character. All protein sequences were screened for potential druggable allosteric sites using a probability threshold of 70% for PASSER and a minimum druggability score of 0.70 for DoGSiteScorer. Collectively, these findings identify E9QY26 as a major target within the PPI network and highlight sterol 24-C-methyltransferase (Q4W9V1) as a promising secondary target.

**Table 1.** Physicochemical characterization predicted by ExPASy’s ProtParam tool and druggability analysis.

| **Uniprot ID** | **Mw** | **pI** | **InsIndex** | **AliIndex** | **GRAVY** | **PASSER** | **Dogsitescorer** |  |
|  |  |  |  |  |  |  | **SSc** | **DSc** |
|---|---|---|---|---|---|---|---|---|
| E9QY26 | 58.93 | 7.64 | 43.95 | 89.48 | -0.12 | 95.65 | 0.68 | 0.81 |
| E9R5G2 | 52.68 | 8.93 | 42.61 | 100.12 | 0.14 | 46.47 | 0.62 | 0.80 |
| Q4W9V1 | 42.57 | 5.98 | 29.88 | 67.14 | -0.44 | 71.35 | 0.64 | 0.80 |
| Q4WAG4 | 54.72 | 6.10 | 49.14 | 84.95 | -0.31 | 45.58 | 0.58 | 0.82 |
| Q4WJJ9 | 58.94 | 8.74 | 42.90 | 95.44 | 0.14 | 58.37 | 0.65 | 0.79 |
| Q4WKA5 | 56.38 | 8.03 | 40.39 | 102.17 | 0.23 | 63.90 | 0.65 | 0.79 |
| Q4WNT5 | 58.06 | 8.67 | 42.96 | 86.89 | -0.22 | 48.99 | 0.60 | 0.80 |
| Q4WQ42 | 49.56 | 6.47 | 45.74 | 88.07 | -0.19 | 62.04 | 0.64 | 0.81 |
| Q4X116 | 15.64 | 8.82 | 33.68 | 101.77 | 0.46 | 34.47 | 0.52 | 0.79 |

### Virtual Screening and Molecular Dynamics Simulation

Following target selection, three-dimensional (3D) molecular models were obtained for each protein, and their potential druggable regions were identified. For E9QY26, the docking grid was centered at x = −80.75, y = 212.27, and z = −17.78, with dimensions of 20 × 20 × 20 (Figure 3A). For Q4W9V1, the grid center coordinates were x = 5.19, y = −1.60, and z = −3.56, with the same grid dimensions (20 × 20 × 20) (Figure 3D).

**Figure 3.**
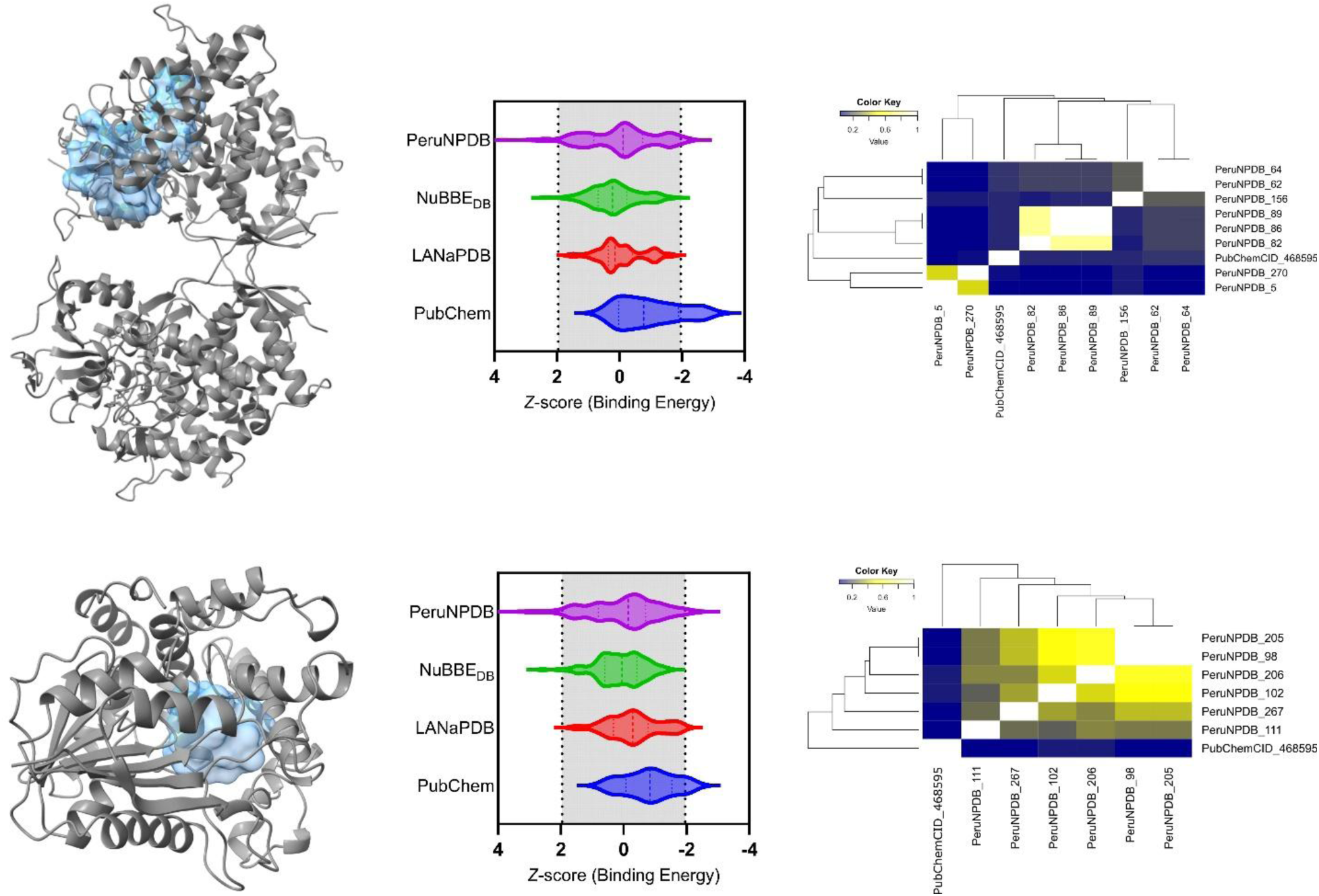
Virtual screening and natural product prioritization. Identification of druggable pockets in E9QY26 (A) and Q4W9V1 (D). Virtual screening results and binding affinity analysis (Z-score) to assess candidate compounds for E9QY26 (B) and Q4W9V1 (E). Heatmaps are generated with a Tanimoto scoring matrix of similar structures among compounds for E9QY26 (C) and Q4W9V1 (F).

Subsequently, virtual screening was performed on the 449-molecule dataset against both targets, using a z-score threshold of ±1.96, corresponding to a two-tailed significance level of p < 0.05, to select candidate compounds. Eight compounds were identified as potential binders of E9QY26 (Figure 3B), while six compounds exhibited affinity for Q4W9V1 (Figure 3E). Notably, the commercially available antifungal drug posaconazole also demonstrated high affinity for both targets. Accordingly, Tanimoto-based clustering was employed to assess structural similarity within the compound set using molecular fingerprints that capture key structural features and enable pairwise similarity comparisons. Hierarchical clustering based on Tanimoto distance (ranging from 0 to 1) revealed distinct patterns of structural relationships across the selected compounds. For E9QY26, two compounds were identified as structurally unique: pelargonidin-3-caffeoylrutinoside-5-glucoside (PeruNPDB_82) and feoforbide ethyl ester (PeruNPDB_156) (Figure 3C). Similarly, four compounds were classified as unique for sterol Q4W9V1: friedelin (PeruNPDB_267), campesterol (PeruNPDB_205), ent-pimara-8(14),15-dien-19-oic acid (PeruNPDB_111), and D5-avenasterol (PeruNPDB_102) (Figure 3F). These compounds and their physicochemical properties are listed in Table 2. Thermodynamic parameters were estimated from a snapshot obtained after 500 ns of NPT molecular dynamics simulation (MDS). Protein backbone stability was evaluated using the root mean square deviation (RMSD) and residue-wise root mean square fluctuation (RMSF). Protein compactness was assessed through the radius of gyration (Rg), which provides insights into structural organization and folding behavior. Additionally, the solvent-accessible surface area (SASA) was calculated to characterize the protein surface exposed to the solvent. These structural parameters help identify conformational changes induced by external perturbations, including ligand binding, which may alter solvent exposure and the accessibility of hydrophobic residues. Results for E9QY26:PeruNPDB_82, E9QY26:PeruNPDB_156, and E9QY26:posaconazole are shown in Figure 4, while for Q4W9V1:PeruNPDB_267, Q4W9V1:PeruNPDB_205, Q4W9V1:PeruNPDB_111, Q4W9V1:PeruNPDB_102, and Q4W9V1:terbinafine are shown in Figure 6.

**Figure 4.**
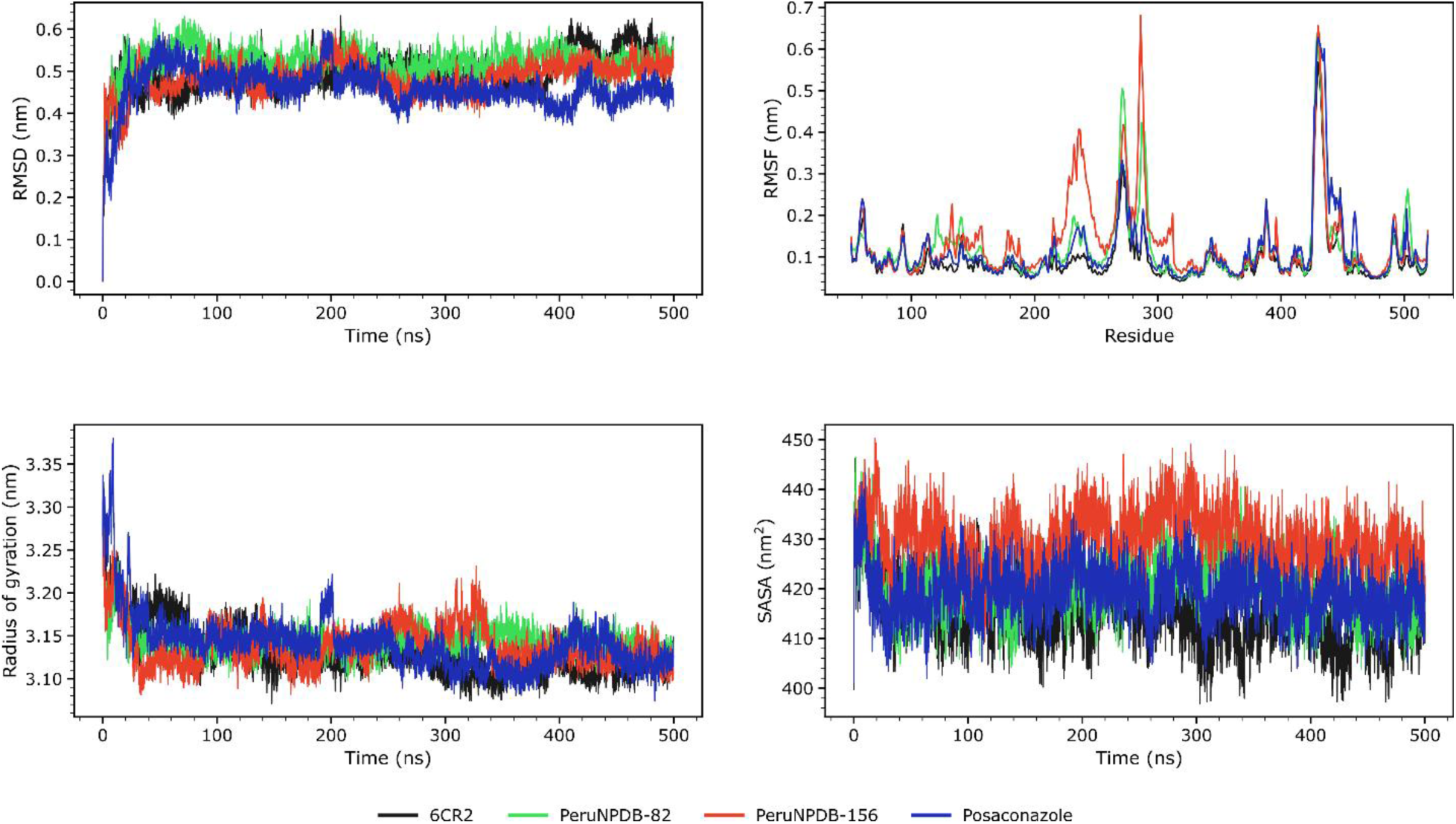
Representation of MDS trajectories over 500 ns for Sterol 14-alpha demethylase CYP51B (ID: E9QY26), PeruNPDB_82, PeruNPDB_156 and posaconazole. The figures show the root-mean-square deviation (RMSD) (A), the root-mean-square fluctuations (RMSF) (B), the radius of gyration (RG) (C), and the solvent-accessible surface area (SASA) (D).

**Table 2.** Natural compounds’ physicochemical properties selected in the PeruNPDB.

| **PeruNPDB ID** | **PubChem CID** | **Name** | **Target** | **Mw** | **cLogP** | **cLogS** | **H-A** | **H-D** | **TPSA** |
|---|---|---|---|---|---|---|---|---|---|
| PeruNPDB_82 | NF | pelargonidin-3-caffeoylrutinoside-5-glucoside | E9QY26 | 904.82 | -1.28 | -3.86 | 22 | 13 | 353.90 |
| PeruNPDB_267 | 91472 | Friedelin | Q4W9V1 | 426.73 | 7.59 | -6.97 | 1 | 0 | 17.07 |
| PeruNPDB_205 | 173183 | Campesterol | Q4W9V1 | 400.69 | 7.40 | -6.40 | 1 | 1 | 20.23 |
| PeruNPDB_156 | 135462638 | Feoforbide Ethyl Ester | E9QY26 | 620.75 | 5.19 | -6.18 | 9 | 2 | 121.94 |
| PeruNPDB_111 | 10116 | ent-pimara-8(14),15-dien-19-oic acid | Q4W9V1 | 302.46 | 4.33 | -4.31 | 2 | 1 | 37.30 |
| PeruNPDB_102 | 91753899 | D5-avenasterol | Q4W9V1 | 468.76 | 8.75 | -6.98 | 2 | 0 | 26.30 |

Posaconazole showed the highest overall structural stability, as reflected in its lower RMSD values, though it showed minor fluctuations during the simulation. PeruNPDB_156 was linked to greater local flexibility in certain residue regions and a generally higher SASA, indicating ligand-induced changes in protein dynamics and surface exposure (Figure 4D). By comparison, PeruNPDB_82 had slightly higher RMSD values but retained a relatively stable global RMSD (Figure 4A) and RMSF (Figure 4B) pattern with fewer fluctuations. In addition, Figure 5 indicates that PeruNPDB_82 forms hydrogen bonds with Phe-234, Ser-502, and Leu-503. PeruNPDB_156, however, does not form hydrogen bonds with the enzyme and instead shows hydrophobic interactions. Posaconazole, meanwhile, engages in π–π stacking interactions with Tyr-122 and Phe-504. The molecular mechanics Generalized Born surface area (ΔMM-GBSA) decomposition showed that PERUNPDB_82 has the strongest predicted binding affinity, with ΔTOTAL = -45.92 ± 5.46 kcal/mol, surpassing both PERUNPDB_156 (ΔTOTAL = -38.81 ± 3.15 kcal/mol) and the reference drug Posaconazole (ΔTOTAL = -32.22 ± 3.64 kcal/mol). In addition, PERUNPDB_82 contributed a pronounced electrostatic term (ΔEEL = -31.06 ± 8.02 kcal/mol), more than twice that of Posaconazole (ΔEEL = -13.44 ± 10.18 kcal/mol), implying strong directional interactions such as hydrogen bonding or salt bridge formation at the active site (Table 3).

**Figure 5.**
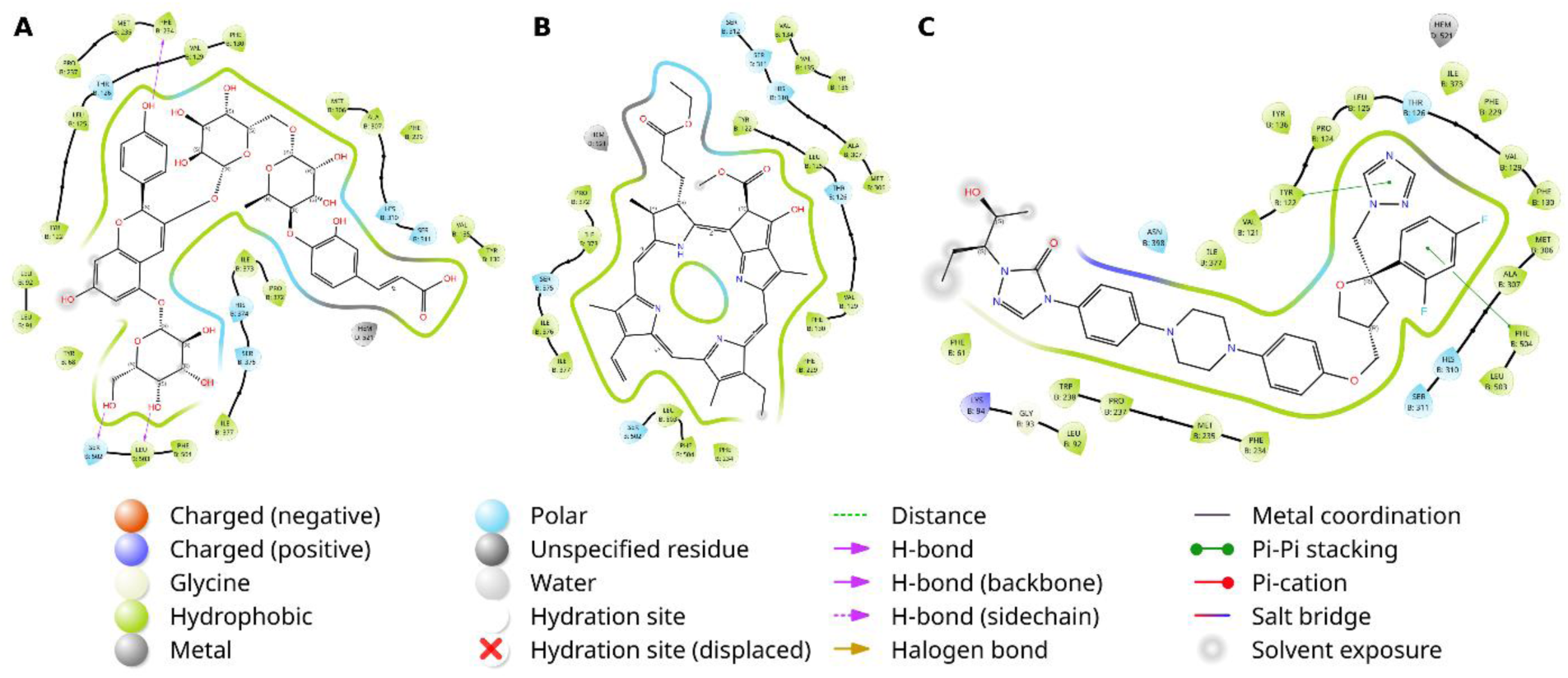
2D representation of the top inhibitors with Sterol 14-alpha demethylase CYP51B (ID: E9QY26) and compounds computed from a 500 ns MD simulation. PeruNPDB_82 (A), PeruNPDB_156 (B), and posaconazole (C). The bottom legends identify the types of interactions and bonds with their corresponding color codes.

**Table 3.** Average value of the binding free energy determined by the MM/PBSA method on MDS trajectories over 500 ns for Sterol 14-alpha demethylase CYP51B (ID: E9QY26), PeruNPDB_82, PeruNPDB_156, and posaconazole

| **Energy** | **PERUNPDB – 82** |  | **PERUNPDB – 156** |  | **POSACONAZOLE** |  |
|  | **Average** | **DesV** | **Average** | **DesV** | **Average** | **DesV** |
|---|---|---|---|---|---|---|
| ΔVDWAALS | -79.32 | 4.06 | -72.51 | 3.39 | -65.62 | 3.51 |
| ΔEEL | -31.06 | 8.02 | -17.96 | 3.81 | -13.44 | 10.18 |
| ΔEGB | 75.84 | 5.73 | 60.74 | 3.85 | 55.42 | 8.80 |
| ΔESURF | -11.38 | 0.56 | -9.07 | 0.35 | -8.58 | 0.49 |
| ΔGGAS | -110.38 | 9.00 | -90.47 | 4.73 | -79.06 | 10.12 |
| ΔGSOLV | 64.46 | 5.52 | 51.67 | 3.76 | 46.84 | 8.72 |
| ΔTOTAL | -45.92 | 5.46 | -38.81 | 3.15 | -32.22 | 3.64 |

ΔVDWAALS, Van DerWaals energy; ΔEel, electrostatic interaction energy; ΔEgb, electrostatic contribution to the free energy calculated by the generalized Born (polar contribution to solvation energy); ΔEsurf, nonpolar component of the solvation energy; ΔGgas, estimated phase-gas binding free energy; ΔGsolv, estimated binding free energy in solvent (total solvation energy); ΔGTOTAL, estimated binding free energy. Values of energy in kcal.mol−1.

Figure 6 indicates that Terbinafine maintains a stable complex with the receptor, with RMSD values staying within a narrow range. PerunNPDB_102 reaches stability quickly and remains at the lowest RMSD values (Figure 6A), suggesting very limited structural variation and strong stability, while also showing the lowest and most uniform Rg values (Figure 6C), which confirms that the protein stays highly compact after binding this ligand. In addition, PeruNPDB_102 produced the lowest SASA value among the compounds, indicating that its binding promotes a pronounced hydrophobic collapse or packing effect that decreases solvent exposure (Figure 6D). PeruNPDB_102 forms a hydrogen bond with Tyr-89; PeruNPDB_111 shows hydrophobic and electrostatic interactions with Arg-322; PeruNPDB_205 exhibits hydrophobic interactions; PeruNPDB_267 forms a hydrogen bond with Asp-257; and Terbinafine displays hydrophobic interactions (Figure 7). Table 4 shows that the MM-GBSA computational analysis identified clear differences in the binding energetics of the tested ligands, with PERUNPDB_102 exhibiting the strongest affinity overall. Its binding profile, defined by a highly favorable total free energy of binding ΔTOTAL = -41.00 ± 3.51 kcal/mol, is notably better than that of the reference compound, terbinafine (ΔTOTAL = -23.19 ± 3.88 kcal/mol). A closer look at the energy components indicates that PERUNPDB_102 binds mainly through non-polar interactions rather than electrostatic effects. In particular, it shows a very strong Van der Waals contribution (ΔVDWAALS = -62.70 ± 3.61 kcal/mol) and a favorable non-polar desolvation energy (ΔESURF = -8.19 ± 0.37 kcal/mol). Together, these results point to excellent steric fit and strong hydrophobic interactions within the receptor’s active site.

**Figure 6.**
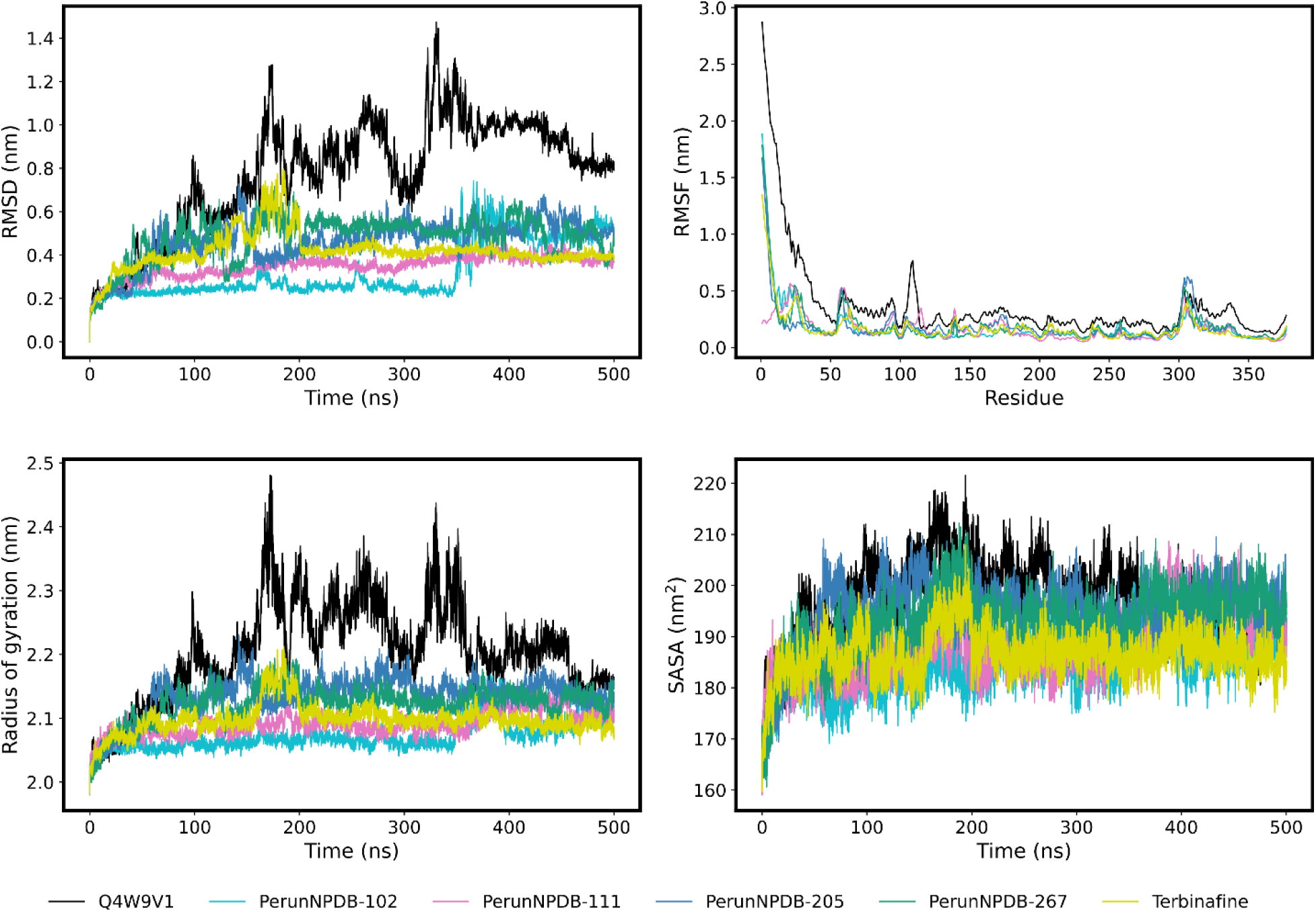
Representation of MDS trajectories over 500 ns for Sterol 24-C-methyltransferase erg6 (ID: Q4W9V1), PeruNPDB_267, PeruNPDB_205, PeruNPDB_111, PeruNPDB_102, and terbinafine. The figures show the root-mean-square deviation (RMSD) (A), the root-mean-square fluctuations (RMSF) (B), the radius of gyration (RG) (C), and the solvent-accessible surface area (SASA) (D).

**Figure 7.**
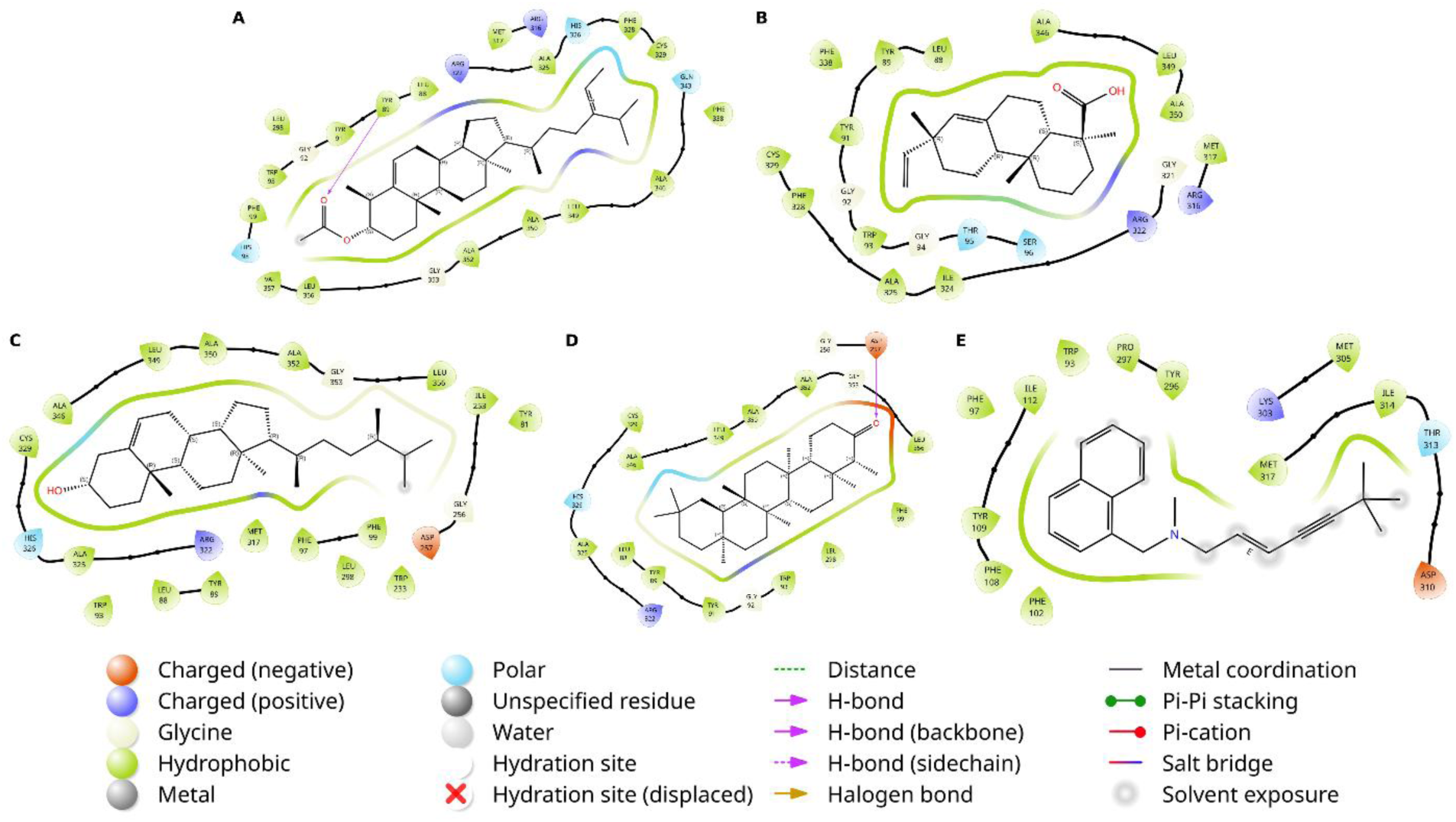
2D representation of the top inhibitors with Sterol 24-C-methyltransferase erg6 (ID: Q4W9V1) and compounds computed from a 500 ns MD simulation. PeruNPDB_267 (A), PeruNPDB_205 (B), PeruNPDB_111 (C), PeruNPDB_102 (D), and terbinafine (E). The bottom legends identify the types of interactions and bonds with their corresponding color codes.

**Table 4.** Average value of the binding free energy determined by the MM/PBSA method on Sterol 24-C-methyltransferase erg6 (ID: Q4W9V1), PeruNPDB_267, PeruNPDB_205, PeruNPDB_111, PeruNPDB_102, and terbinafine.

| **Energy** | **PERUNPDB – 102** |  | **PERUNPDB – 111** |  | **PERUNPDB – 205** |  | **PERUNPDB – 267** |  | **TERBINAFINA** |  |
|  | **Average** | **DesV** | **Average** | **DesV** | **Average** | **DesV** | **Average** | **DesV** | **Average** | **DesV** |
|---|---|---|---|---|---|---|---|---|---|---|
| ΔVDWAALS | -62.70 | 3.61 | -34.37 | 4.35 | -58.15 | 2.66 | -55.06 | 2.71 | -33.95 | 4.55 |
| ΔEEL | -0.26 | 3.04 | -1.26 | 2.60 | -7.48 | 2.33 | 0.50 | 2.27 | -2.91 | 2.09 |
| ΔEGB | 30.15 | 2.92 | 18.27 | 3.06 | 41.60 | 2.80 | 25.53 | 3.51 | 18.51 | 3.07 |
| ΔESURF | -8.19 | 0.37 | -4.57 | 0.53 | -7.09 | 0.22 | -6.72 | 0.23 | -4.83 | 0.54 |
| ΔGGAS | -62.96 | 4.29 | -35.63 | 4.97 | -65.63 | 3.39 | -54.56 | 3.69 | -36.86 | 5.61 |
| ΔGSOLV | 21.96 | 2.89 | 13.70 | 2.79 | 34.50 | 2.74 | 18.81 | 3.42 | 13.68 | 2.72 |
| ΔTOTAL | -41.00 | 3.51 | -21.94 | 3.67 | -31.13 | 3.33 | -35.75 | 2.92 | -23.19 | 3.88 |

ΔVDWAALS, Van DerWaals energy; ΔEel, electrostatic interaction energy; ΔEgb, electrostatic contribution to the free energy calculated by the generalized Born (polar contribution to solvation energy); ΔEsurf, nonpolar component of the solvation energy; ΔGgas, estimated phase-gas binding free energy; ΔGsolv, estimated binding free energy in solvent (total solvation energy); ΔGTOTAL, estimated binding free energy. Values of energy in kcal.mol−1.

## Discussion

The present investigation sought to identify natural products (NPs) derived from Peruvian biodiversity exhibiting potential antifungal activity against *Aspergillus fumigatus*, specifically targeting the ergosterol biosynthesis pathway. The computational workflow prioritized sterol 14-α demethylase CYP51B (E9QY26) as the primary molecular target and sterol 24-C-methyltransferase Erg6 (Q4W9V1) as the secondary target. Subsequent screening of the PeruNPDB repository yielded two lead candidates for CYP51B (PeruNPDB_82 and PeruNPDB_156) and four for Erg6 (PeruNPDB_267, PeruNPDB_205, PeruNPDB_111, and PeruNPDB_102). Notably, PeruNPDB_82, PeruNPDB_156, and PeruNPDB_102 demonstrated more favorable predicted binding free energies than the respective reference controls, posaconazole and terbinafine (Tables 3 and 4).

Protein–protein interaction (PPI) network analysis demonstrated that E9QY26 resides within a densely interconnected functional module of sterol biosynthesis enzymes. All ten associated proteins exhibited equivalent Maximal Clique Centrality (MCC) scores (Figure 1A) and shared functional enrichment in steroid and ergosterol biosynthetic processes (Figure 1B). This topological organization supports the premise that pharmacological modulation of an enzyme embedded within a tightly coupled pathway can induce systemic perturbations across global metabolic flux—a rationale underpinning the ascendancy of network pharmacology over traditional single-target paradigms (Hopkins, 2008). Furthermore, *A. fumigatus* displays genetic redundancy within this pathway via two 14-α demethylase paralogs, *cyp51A* and *cyp51B (Hopkins, 2008)*. Although clinical azole resistance is predominantly driven by alterations in *cyp51A* (such as the TR34/L98H tandem repeat/point mutation) (Snelders et al., 2008), the concurrent association of commercial azoles with both E9QY26 and Q4WNT5 in the STITCH interaction network (Figure 1C) underscores the pharmacological relevance of both isoenzymes. Moreover, the heightened accumulation of eburicol observed in *cyp51B*-deficient mutants relative to *cyp51A*-deficient strains indicates that CYP51B exerts a substantial influence on pathway flux (Alcazar-Fuoli & Mellado, 2012), independent of the primary role of CYP51A in mediating drug resistance. The identification of the ATP-binding cassette (ABC) efflux transporter AtrF within the network (Figure 1C) introduces an additional variable. Given that *atrF* overexpression correlates with itraconazole resistance in clinical isolates (Slaven et al., 2002), the therapeutic efficacy of any putative CYP51B inhibitor will depend on its capacity to achieve sufficient intracellular accumulation within the fungal cell—a parameter necessitating empirical validation for the proposed candidates.

Physicochemical profiling and druggability assessments (Table 1) governed target prioritization. While all network proteins surpassed the 0.70 DoGSiteScorer drug score threshold, the binding-site probability estimated by PASSer served as the primary discriminating metric. E9QY26 achieved the highest probability (95.65%), whereas Q4W9V1 was the sole remaining protein to exceed the 70% cutoff (71.35%). Conversely, enzymes such as squalene epoxidase (E9R5G2) exhibited a comparable drug score (0.80) but a substantially lower probability (46.47%), thereby failing to satisfy the combined selection criteria. The prioritization of Erg6 is further substantiated by recent biological evidence. Erg6 catalyzes the S-adenosylmethionine-dependent methylation at the C-24 position upstream of CYP51; the *erg6* locus is essential for the viability of *A. fumigatus* and related *Aspergillus* species, and its genetic repression attenuates mortality in a murine model of invasive aspergillosis (Xie et al., 2024). Because mammalian sterol biosynthesis yields cholesterol—which lacks a C-24 methyl moiety (Xie et al., 2024) —this enzymatic step presents a promising window for selective antifungal intervention. Nevertheless, the functional interplay between Erg6 and azole antifungals remains intricate: partial repression of Erg6A diminishes the synthesis of eburicol (the CYP51 substrate whose toxic accumulation mediates azole fungicidal activity) and has been linked to elevated azole resistance (Elsaman et al., 2024), whereas independent investigations have reported wild-type susceptibility in *erg6*-repressed strains (Xie et al., 2024). Consequently, pharmacological synergy between Erg6 inhibitors and azoles cannot be assumed *a priori* and warrants rigorous experimental interrogation.

The curated library of 449 unique compounds spanned a broad continuum of physicochemical properties. Principal component analysis (Figure 2A) revealed that NPs from PeruNPDB, LANaPDB, and NuBBEDB occupy overlapping regions of chemical space, with PeruNPDB exhibiting particularly extensive dispersion. This distribution aligns with the previously characterized structural heterogeneity of PeruNPDB (Barazorda-Ccahuana et al., 2023) and the expansive chemical space inherent to known NPs (Chen et al., 2018). The structural similarity network (Figure 2B) delineated numerous clusters of congeneric molecules alongside structurally isolated singletons, with the majority of nodes displaying low-to-moderate Tanimoto similarity (0–0.5) relative to clinical azoles. This structural divergence indicates that the library contributes novel molecular scaffolds—a highly advantageous attribute for identifying mechanisms of action less susceptible to cross-resistance centered on the azole pharmacophore, consistent with the historical role of NPs as reservoirs of structural novelty (Newman & Cragg, 2020).

Structure-based virtual screening identified eight putative ligands for E9QY26 and six for Q4W9V1 (Figure 3B, E). Posaconazole exhibited high predicted affinity toward both targets. While this corroborates the capacity of the computational protocol to retrieve validated ligands for CYP51B, its scoring against Erg6 must be interpreted with circumspection, as it may partially reflect the molecular-weight dependence of empirical scoring functions rather than genuine enzymatic inhibition. Furthermore, the Z-score threshold of ±1.96 identifies relative statistical outliers within the screened dataset rather than absolute binding affinities. Hierarchical clustering based on Tanimoto similarity (Figure 3C, F) facilitated the selection of structurally non-redundant representatives. For CYP51B, PeruNPDB_82 and PeruNPDB_156 exemplified distinct structural chemotypes; additionally, the similarity heatmap indicates that PeruNPDB_82 belongs to a congeneric series of close analogs (PeruNPDB_86 and PeruNPDB_89), providing an avenue for subsequent structure–activity relationship (SAR) exploration. For Erg6, the selected cohort comprised two phytosterols (PeruNPDB_205 and PeruNPDB_102), one triterpenoid (PeruNPDB_267), and one diterpenoid (PeruNPDB_111).

PeruNPDB_82, an acylated anthocyanin (pelargonidin-3-caffeoylrutinoside-5-glucoside), demonstrated the most favorable predicted binding free energy (ΔTOTAL = -45.92 ± 5.46 kcal/mol), surpassing both PeruNPDB_156 (-38.81 ± 3.15 kcal/mol) and the reference control posaconazole (-32.22 ± 3.64 kcal/mol). Its electrostatic interaction energy (ΔEEL = -31.06 ± 8.02 kcal/mol) was more than twofold greater than that of posaconazole, concordant with the extensive hydrogen-bonding network observed within the catalytic pocket (Figure 5A). However, its physicochemical descriptors (Table 2)—a molecular mass of 904.82 Da, 13 hydrogen-bond donors, 22 hydrogen-bond acceptors, a topological polar surface area (TPSA) of 353.90 Å², and a cLogP of -1.28—deviate markedly from classical oral bioavailability and membrane permeability thresholds (Lipinski et al., 2001). These attributes situate PeruNPDB_82 within the "beyond Rule of 5" (bRo5) chemical space, where high target affinity is frequently offset by pharmacokinetic liabilities (Doak et al., 2016). Consequently, clinical translation would likely necessitate non-oral delivery modalities, such as topical or pulmonary administration for invasive pulmonary aspergillosis, or structural simplification as a lead scaffold to generate fewer polar analogs—a hypothesis requiring empirical verification. Additionally, MM-GBSA electrostatic components are known to overestimate the binding affinity of highly polar ligands due to the omission of conformational and solvation entropic penalties (Genheden & Ryde, 2015).

In contrast, PeruNPDB_156 (pheophorbide *a* ethyl ester), a tetrapyrrole derivative generated via chlorophyll catabolism, exhibited an inverse physicochemical profile characterized by pronounced lipophilicity (cLogP = 5.19), moderate TPSA (121.94 Å²), and an absence of intermolecular hydrogen bonds with the enzyme, relying instead on non-polar hydrophobic contacts for complex stabilization (Figure 5B). Ligand binding was accompanied by elevated local backbone flexibility and increased solvent-accessible surface area (SASA) (Figure 4D), indicative of allosteric or local modulation of protein conformational dynamics. Its extended conjugated macrocycle may establish van der Waals or coordination contacts with the catalytic heme prosthetic group, though this mechanism requires structural elucidation. A salient consideration for pharmaceutical development is that pheophorbide derivatives function as photosensitizers, presenting dual potential for light-induced cytotoxicity and antimicrobial photodynamic inactivation (Hamblin, 2016); consequently, comprehensive phototoxicity profiling is imperative.

Posaconazole exhibited the highest conformational stability throughout the simulation, evidenced by the lowest root-mean-square deviation (RMSD) values (Figure 4A), despite yielding a less favorable MM-GBSA binding energy. This apparent divergence between dynamic stability and calculated binding free energy is theoretically anticipated: triazole antifungals bind via coordination of the azole nitrogen atom to the ferric iron of the heme cofactor (Lepesheva & Waterman, 2006) —a coordinate covalent metal–ligand interaction inadequately parameterized by classical non-bonded force fields, resulting in an underestimation of the control’s binding affinity. Accordingly, the energetic advantage observed for the NPs relative to posaconazole must be interpreted strictly as a comparative computational metric rather than definitive evidence of superior potency.

The four candidates prioritized for Erg6 share a distinctly lipophilic profile (cLogP ranging from 4.33 to 8.75), minimal hydrogen-bond donors (0 to 1), and low TPSA values (17.07 to 37.30 Å²) (Table 2). These physicochemical characteristics align with the hydrophobic sterol-binding cavity of an enzyme localized to intracellular lipid droplets (Xie et al., 2024). Complex stabilization was predominantly mediated by alkyl, π-alkyl, and π-sigma interactions with hydrophobic and aromatic residues lining the active site (Figure 7). The structural homology of campesterol (PeruNPDB_205) and Δ⁵-avenasterol (PeruNPDB_102) to C-24-alkylated sterols suggests they may function as competitive substrate or product mimetics, a mechanistic hypothesis requiring confirmation via *in vitro* enzymatic assays.

PeruNPDB_102 exhibited the most favorable estimated binding affinity (ΔTOTAL = -41.00 ± 3.51 kcal/mol), substantially outperforming terbinafine (-23.19 ± 3.88 kcal/mol). Binding was driven primarily by van der Waals (ΔVDWAALS = -62.70 ± 3.61 kcal/mol) and non-polar desolvation (ΔESURF = -8.19 ± 0.37 kcal/mol) energies, accompanied by the lowest RMSD, radius of gyration (Rg), and SASA metrics across the cohort (Figure 6). Collectively, these descriptors characterize a tightly packed protein–ligand complex stabilized by steric complementarity and the hydrophobic effect. Nevertheless, because terbinafine primarily inhibits squalene epoxidase (Erg1) (Petranyi et al., 1984), its inclusion serves strictly as a pathway-level reference ligand rather than a validated Erg6 inhibitor; subsequent investigations should incorporate established sterol methyltransferase inhibitors, such as azasterols, as mechanistically rigorous positive controls. Finally, the extreme lipophilicity (cLogP = 7.40 to 8.75) and poor predicted aqueous solubility (cLogS = -6.40 to -6.98) of the phytosterols and triterpenoid present substantial pharmaceutical formulation challenges that must be addressed during preclinical development (Lipinski et al., 2001).

The conclusions presented herein rely exclusively on *in silico* predictions and should be regarded as hypothesis-generating. Structure-based screening employed empirical scoring functions, and MM-GBSA free energy calculations were derived from single 500 ns molecular dynamics trajectories without explicit entropic corrections, thereby limiting their precision as absolute estimators of binding affinity (Genheden & Ryde, 2015). Moreover, the tertiary structure of Erg6 was retrieved from the AlphaFold Protein Structure Database (Jumper et al., 2021), which omits native cofactors and the surrounding lipid-droplet microenvironment, and its binding pocket exceeded the druggability threshold by a narrow margin (71.35%). Finally, antifungal spectrum, fungal cell-wall/membrane permeability, and susceptibility to ABC-mediated efflux cannot be extrapolated from computational modeling alone.

Notwithstanding these limitations, this study establishes a robust foundation for experimental validation, including the determination of minimum inhibitory concentrations (MIC) and minimum fungicidal concentrations (MFC) against *A. fumigatus*—encompassing azole-resistant clinical isolates—as well as direct enzymatic inhibition assays using recombinant CYP51B and Erg6. Furthermore, the identification of sterol-derived natural scaffolds expands the chemical repertoire available for investigating combinatorial regimens with clinical azoles, given the complex regulatory relationship between Erg6 activity and azole susceptibility (Elsaman et al., 2024). Concurrently, evaluating cytotoxicity in human cell lines remains a mandatory safety prerequisite before advancing these candidates along the drug discovery pipeline.

## Ethics Statement

This study does not involve experiments on animals or human subjects

## Informed Consent Statement

Not applicable.

## Author Contributions

Conceptualization, V.E.V.T., M.A.C.F.; methodology, V.E.V.T., R.E.C, L.P.L.R., M.A.C.F., and validation, V.E.V.T., L.P.L.R.; formal analysis, V.E.V.T., R.E.C, M.A.C.F.; investigation, V.E.V.T., R.E.C, L.P.L.R., M.A.C.F., and resources, V.E.V.T., R.E.C, M.A.C.F.; writing—original draft preparation, V.E.V.T., R.E.C, M.A.C.F.; writing— review and editing, V.E.V.T., R.E.C, M.A.C.F., and supervision, V.E.V.T., R.E.C, M.A.C.F. All authors have read and agreed to the published version of the manuscript.

## Acknowledgments

The authors express their gratitude for the financial support from the Programa Nacional de Investigación Científica y Estudios Avanzados—PROCIENCIA (N°PE501088333-2024-PROCIENCIA).

